# QSAR-Evo: A human-in-the-loop multi-agent framework for QSAR model evolution

**DOI:** 10.64898/2026.12.21.775664

**Authors:** Jinhang Wei, Gustavo Seabra, Chenglong Li, Yanjun Li

## Abstract

Predicting biological activity from molecular structure is a central task in computational drug discovery. However, developing high-performing quantitative structure–activity relationship (QSAR) models remains challenging, requiring interdisciplinary expertise and iterative optimization. Recent advances in agentic AI offer opportunities to automate scientific exploration and model development. Yet real-world evidence that such approaches can achieve leading QSAR performance remains limited. Here we introduce QSAR-Evo, a general human-in-the-loop multi-agent framework for QSAR model development and evolution. Given molecular structures and experimental activity data, agents review the open-world knowledge base, propose modeling strategies and execute workflows for data preparation, feature generation, model training and evaluation. Guided by empirical results, scientific literature and human expertise, the agents iteratively explore and refine new modeling approaches. Researchers can guide this process through natural-language interaction without specialized modeling expertise. A memory system preserves findings, decisions and supporting evidence for researchers and agents to review and reuse across iterations. In the OpenADMET pregnane X receptor (PXR) blind challenge involving more than 350 participants worldwide, we used QSAR-Evo to develop the PXR-Evo model, which topped the Phase I interim leaderboard and ranked second overall on the withheld Phase II test set, first among submissions declaring no proprietary data use. These results demonstrate the practical potential of QSAR-Evo to develop highly competitive QSAR models in real-world applications.

## Introduction

Quantitative structure–activity relationship (QSAR) modeling relates molecular structure to biological activity, enabling activity prediction for new chemicals. ^1,2^ It has become a foundational computational approach in drug discovery. Conventional statistical and machine learning models use predefined molecular descriptors, while deep learning can learn representations directly from molecular structures. ^3,4^ Such predictions guide compound prioritization for synthesis and experimental testing during hit discovery and lead optimization. ^5^

However, developing high-performing QSAR models remains challenging. Structure–activity relationships (SAR) vary across targets and endpoints, while experimental activity data differ across assays, measurement conditions and label formats. ^6^ The relative performance of molecular representations and learning algorithms also varies across targets and datasets. ^7^ QSAR models therefore often require task-specific development or adaptation through iterative evaluation and refinement.^7^ These processes require integrated expertise across chemistry, biology and machine learning. Researchers’ backgrounds and prior knowledge also shape methodological choices, ^8,9^ potentially leaving effective modeling strategies untested and limiting predictive performance. ^10,11^

Agentic AI systems have shown promise in facilitating and automating scientific exploration in biomedical research and drug discovery.^12–18^ However, existing approaches to molecular activity modeling have primarily focused on workflow automation and tool orchestration, with few demonstrations of sustained, open-ended exploration of new QSAR modeling strategies. Such exploration requires agents to identify methodological gaps, propose and implement alternative approaches, and iteratively evaluate and refine them using empirical feedback or accumulated domain knowledge. Moreover, current evaluations largely rely on retrospective benchmarks or curated case studies, providing limited evidence of competitive predictive capacity in independent blind evaluations. Enabling experimental scientists to develop high-performing QSAR models from their own assay data without specialized computational expertise remains a further practical challenge. ^13,19^

Here we introduce QSAR-Evo, a human-in-the-loop multi-agent framework for evidence-guided QSAR model development and evolution. Given molecular structures, experimental activity data and user-defined objectives, agents retrieve scientific literature, propose modeling strategies, implement computational experiments and evaluate their outcomes. Guided by empirical feedback, literature insights and human expertise, agents identify methodological gaps and iteratively develop and refine approaches beyond predefined workflows and toolsets. Human researchers can steer key decisions through conversation, while a memory system links findings and decisions to supporting evidence for review and reuse across iterations. Expert mode enables close technical guidance, whereas Auto mode delegates routine modeling decisions to agents to support researchers without computational and AI expertise. Both modes are available through a desktop application.

To assess whether this workflow can support the development of competitive QSAR models, we participated in the OpenADMET pregnane X receptor (PXR) induction blind challenge, an open international prediction competition. ^20^ Working iteratively with QSAR-Evo, we developed PXR-Evo, a PXR activity predictor that integrates single-dose screening information, two- and three-dimensional molecular features, dedicated regressors for highly active molecules, and calibration of low-activity predictions. In the activity prediction track, which attracted more than 350 participants worldwide, PXR-Evo ranked first on the Phase I interim leaderboard, achieving a mean absolute error (MAE) of 0.400 in pEC_50_ prediction across the full blinded test set of 513 compounds. In the Phase II evaluation on the withheld Set 2, PXR-Evo ranked second overall and first among submissions declaring no proprietary data use. ^21,22^ These prospective prediction results support the practical utility of QSAR-Evo for developing competitive QSAR models in a real-world blind prediction setting.

## Results

### QSAR-Evo Overview

QSAR-Evo is a general human-in-the-loop multi-agent framework for iterative QSAR model development (Fig. 1). Human researchers define QSAR objectives and evaluation criteria, and provide molecular data and experimental context. A user-editable, open-world knowledge base integrates expert knowledge, scientific literature and information retrieved through automated web searches to guide modeling strategy development (Fig. 1a). The ORCHESTRATOR agent maintains the overall research context, coordinates specialized agents operating in independent contexts and integrates their outputs (Fig. 1b). Drawing on the empirical results, knowledge base, and researcher guidance, the ORCHESTRATOR engages the IDEA agent to identify methodological gaps and propose new modeling strategies, which are selected by researchers or autonomously by the ORCHESTRATOR within delegated authority. The EXECUTE agent implements and runs computational experiments in a sandbox, uses runtime feedback to resolve technical issues, and saves code and results while recording execution settings in run manifests. The EVALUATE independently recomputes performance metrics and compares candidate models under agreed evaluation conditions, returning findings to the ORCHESTRATOR to guide subsequent iterations. On demand, the REPRODUCE agent reruns experiments from saved manifests to assess reproducibility, while the CURATOR agent synthesizes research findings, feedback and decisions for future reuse.

**Figure 1:**
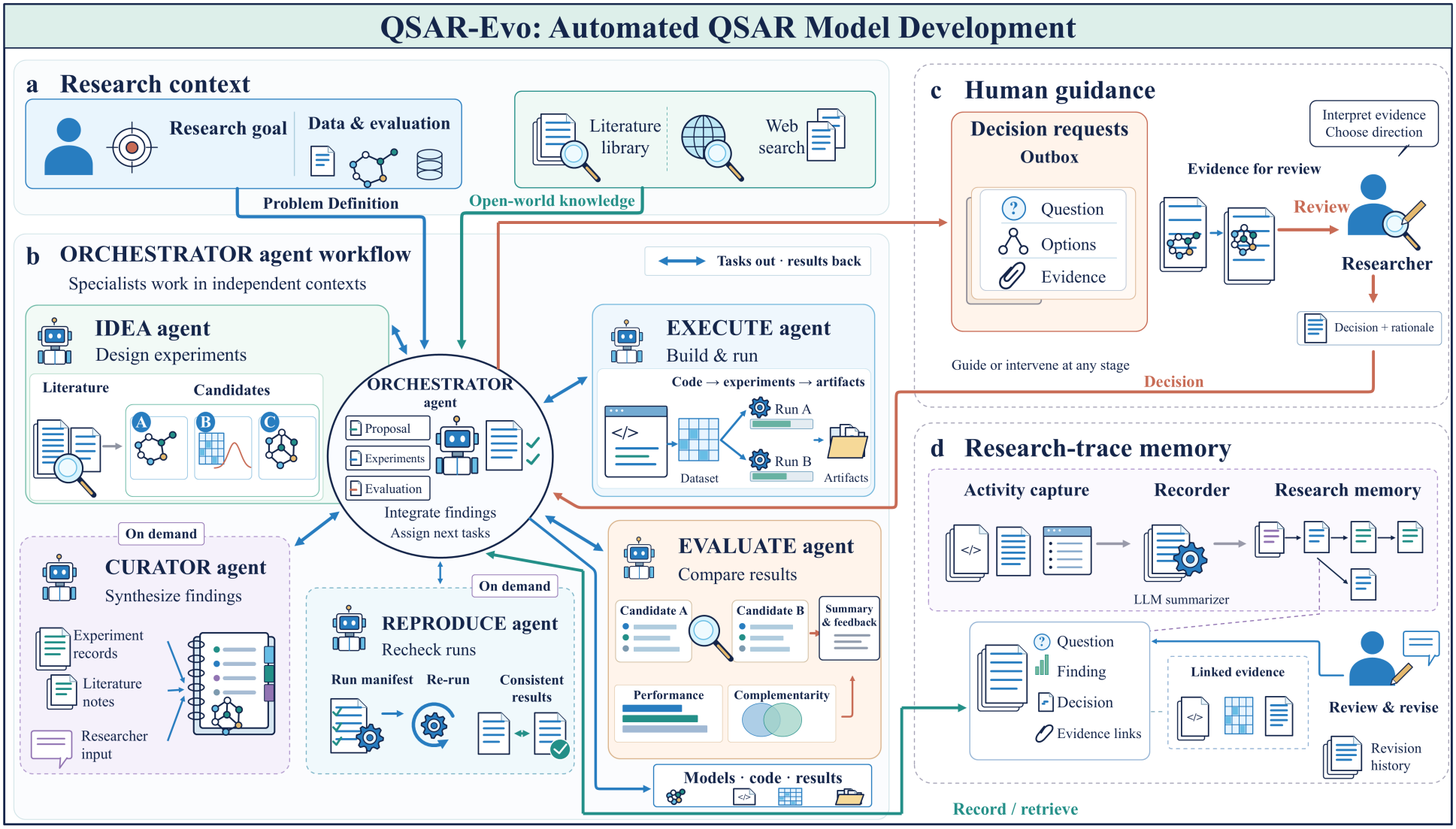
Human-in-the-loop QSAR model development with QSAR-Evo. **a,** Researchers specify the prediction task, data and evaluation criteria. The literature library and web search provide evidence for candidate approaches. **b,** The ORCHESTRATOR assigns tasks to specialists working in separate contexts. IDEA proposes experiments, EXECUTE implements them and EVALUATE compares the results. REPRODUCE checks earlier runs and CURATOR synthesizes findings as needed. Paired blue arrows show assignments and returned reports. **c,** A decision request presents a question, options and supporting evidence. Researchers can select an option or revise the plan, and the ORCHESTRATOR uses their response to assign the next task. **d,** The Recorder links findings and decisions to their source files. Researchers can review these records, and agents can retrieve them in later iterations.

As a human-in-the-loop multi-agent framework, QSAR-Evo enables researchers to guide and interrupt model development through open-ended conversations with the ORCHESTRATOR, providing domain expertise, corrections and new ideas. In Expert mode, the ORCHESTRATOR submits structured decision requests with candidate options and supporting evidence to the Outbox queue when researcher input is required (Fig. 1c and Fig. S6). The ORCHESTRATOR incorporates researcher feedback and decisions into the research context to replan subsequent tasks.

An evolving, provenance-aware research-trace memory graph preserves findings, decisions and supporting evidence across iterations (Fig. 1d). Automated capture hooks collect research activities and file references. A Recorder based on a large language model (LLM) summarizes captured information in batches, structuring it into graph nodes that link research questions, findings, decisions and evidence (Fig. 2). Researchers can review, confirm or revise these records, with revision histories retained, while agents retrieve relevant findings and evidence to inform subsequent iterations. QSAR-Evo offers two research modes that share a common agentic architecture but differ in the balance between researcher control and agent autonomy. Expert mode enables researchers to provide open-ended technical guidance, whereas Auto mode uses structured prompts to automate routine modeling decisions while minimizing the need for technical intervention. Both modes are accessible through a desktop application supporting both cloud-hosted and locally deployed LLMs. Figure 3 shows the application interface for a PXR case study.

**Figure 2:**
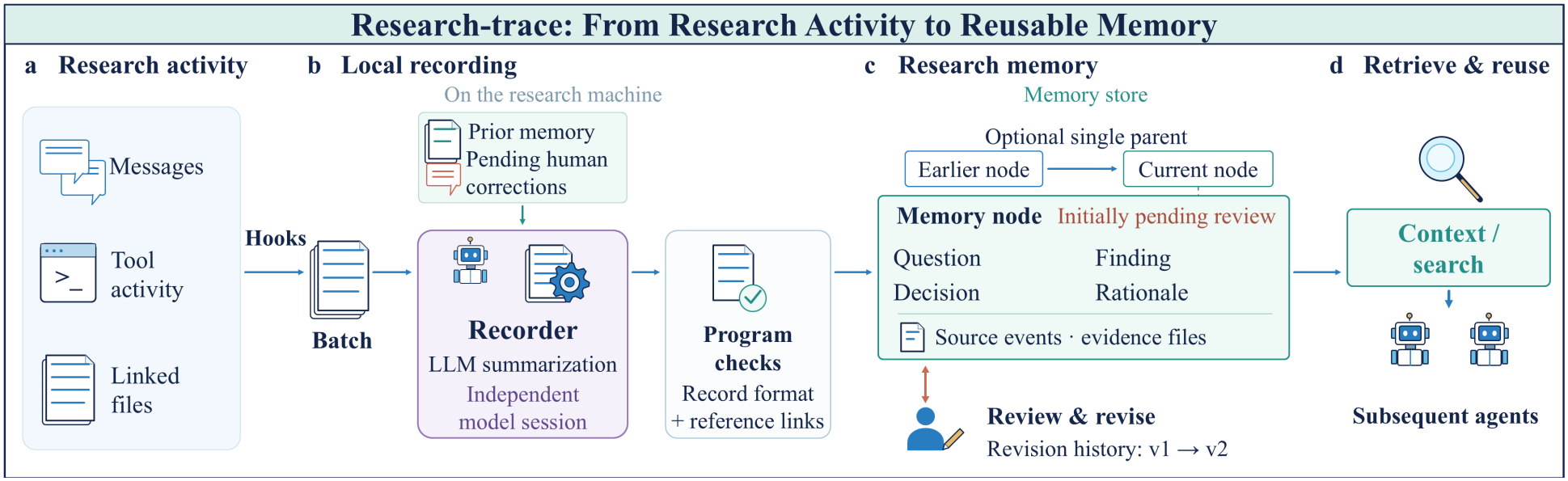
How research-trace turns project activity into reusable research memory. **a,** Software hooks collect messages, tool activity and references to files into batches. **b,** On the researcher’s computer, the Recorder summarizes each batch in a separate language model session using earlier records and pending corrections. The application checks the format and evidence links before storing the record. **c,** Each local memory record links a question or decision to its findings, rationale and supporting evidence. It can link to a parent record. Researchers can confirm or revise pending records, and the revision history preserves earlier versions. **d,** Agents retrieve relevant records and linked evidence to inform subsequent experiments.

**Figure 3:**
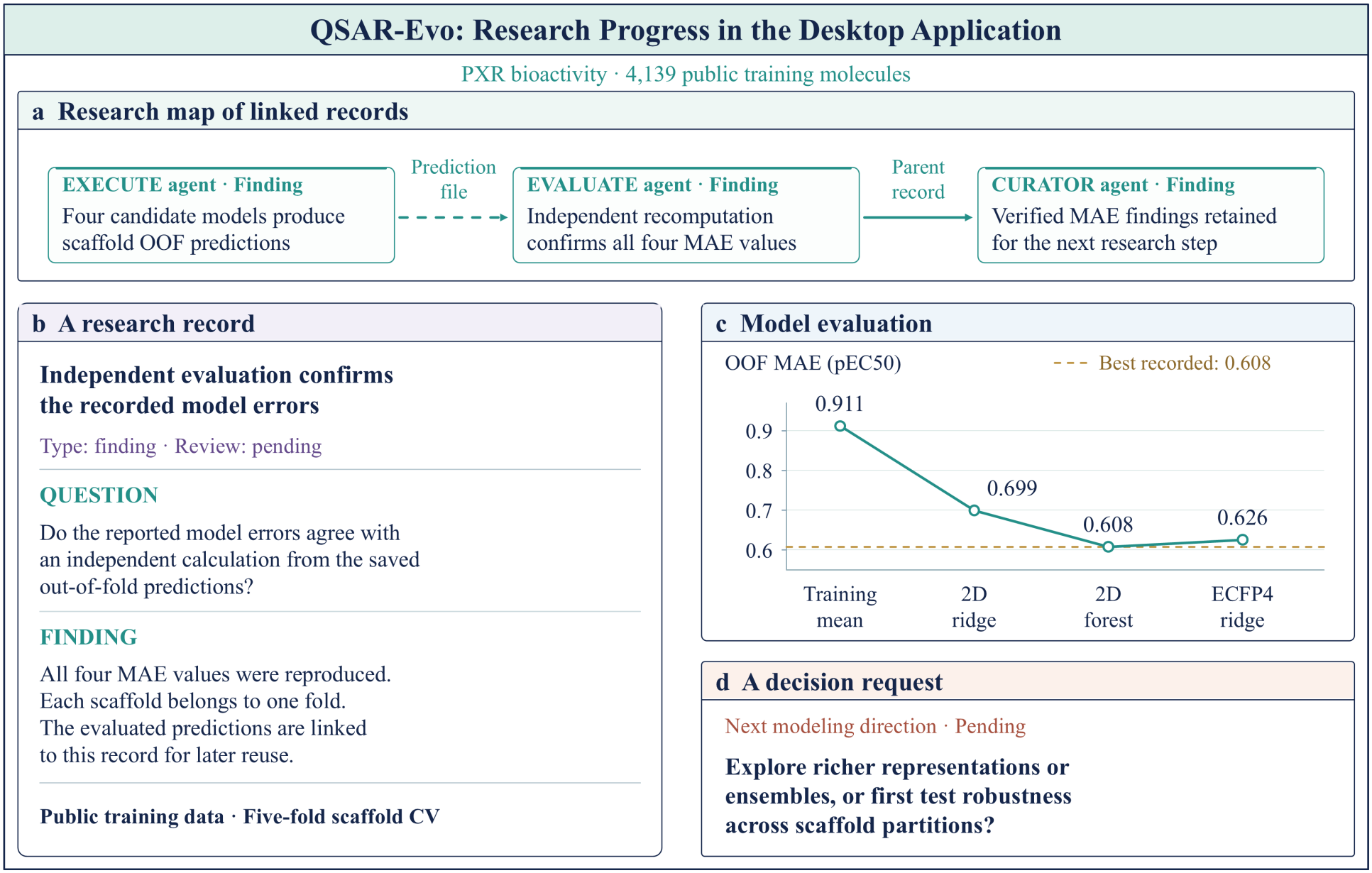
From model evaluation to a research decision in the QSAR-Evo desktop application. This PXR activity example uses 4,139 public training compounds. The records are abridged and redrawn for readability. **a,** EXECUTE saves predictions for four candidates. EVALUATE independently checks their errors, and CURATOR records the verified results. Arrows identify the shared prediction file and the link to the preceding record. **b,** The evaluation record shows the question, the checks performed and the supporting predictions. **c,** Each point gives the mean absolute error (MAE) in pEC_50_ units pooled across the same five held-out scaffold folds. The dashed line marks the lowest MAE among the four candidates. **d,** The pending request asks the researcher whether to explore additional representations and ensembles or first test robustness to different scaffold splits.

### Real-World QSAR Model Development in the OpenADMET PXR Challenge

#### OpenADMET PXR blind challenge

PXR is a xenobiotic-sensing nuclear receptor that senses foreign compounds and regulates genes for drug-metabolizing enzymes and transporters. Unintended PXR activation can accelerate the metabolism of co-administered drugs and promote toxic metabolite formation, contributing to drug–drug interactions, hepatotoxicity and chemoresistance. ^20,23^ Predicting PXR activity remains challenging because its large, flexible ligand-binding pocket accommodates structurally diverse compounds in multiple orientations, complicating the modeling of SAR. ^24^

The OpenADMET challenge provided a large-scale PXR screening dataset comprising 10,875 compounds with single-dose activity measurements, a partially overlapping set of 4,140 compounds with pEC_50_ values derived from dose-response assays, and a separate blind test set of 513 analogues. Derived from analog expansion around confirmed actives, the test set was designed to mimic lead optimization, encompassing fine-grained SAR and activity cliffs. ^20,25^ Participants predicted pEC_50_ values for two test subsets, namely Set 1 (253 compounds) and Set 2 (260 compounds), with mean absolute error (MAE) as the primary ranking metric (Table 1).

**Table 1:** Datasets provided in the challenge.

| Dataset | Information provided |
|---|---|
| Screening at a single concentration | log<sub>2</sub> readings of response fold change (FC), assay concentrations, and statistical information |
| PXR dose-response | pEC<sub>50</sub> values for 4,140 training compounds, with maximal effects and measurement uncertainty |
| Counter-screen | pEC<sub>50</sub> and maximal effects in a control system without PXR expression (PXR-null), used to identify nonspecific signals |
| Set 1 | 253 test molecules, with experimental labels released in Phase II |
| Set 2 | 260 test molecules, with labels blinded until the final submission |

The competition proceeded in two phases. In Phase I, participants submitted predictions for all 513 compounds; the live leaderboard was based on Set 1, while a subsequent interim leaderboard evaluated predictions across both sets. In Phase II, Set 1 labels were released to support further model refinement, whereas final rankings were based on performance on the withheld Set 2. ^21,22^

#### PXR-Evo development and architecture

During the OpenADMET PXR challenge, we worked iteratively with QSAR-Evo to develop PXR-specific QSAR models for pEC_50_ prediction, using MAE as the primary evaluation metric. Candidate models were evaluated using out-of-fold (OOF) predictions from scaffold-based cross-validation, assessing both their individual predictive performance and incremental contributions to the developing ensemble. Researchers and agents jointly reviewed model performance and supporting evidence from successive iterations, incorporating feedback from the Phase I leaderboard and released Set 1 labels in Phase II to guide model refinement. This iterative human–AI collaboration yielded PXR-Evo, an ensemble-based QSAR model whose final architecture comprises five layers (Fig. 4). The Phase I version comprised the first four layers (L1–L4), with L5 introduced in Phase II to further refine predictions.

**Figure 4:**
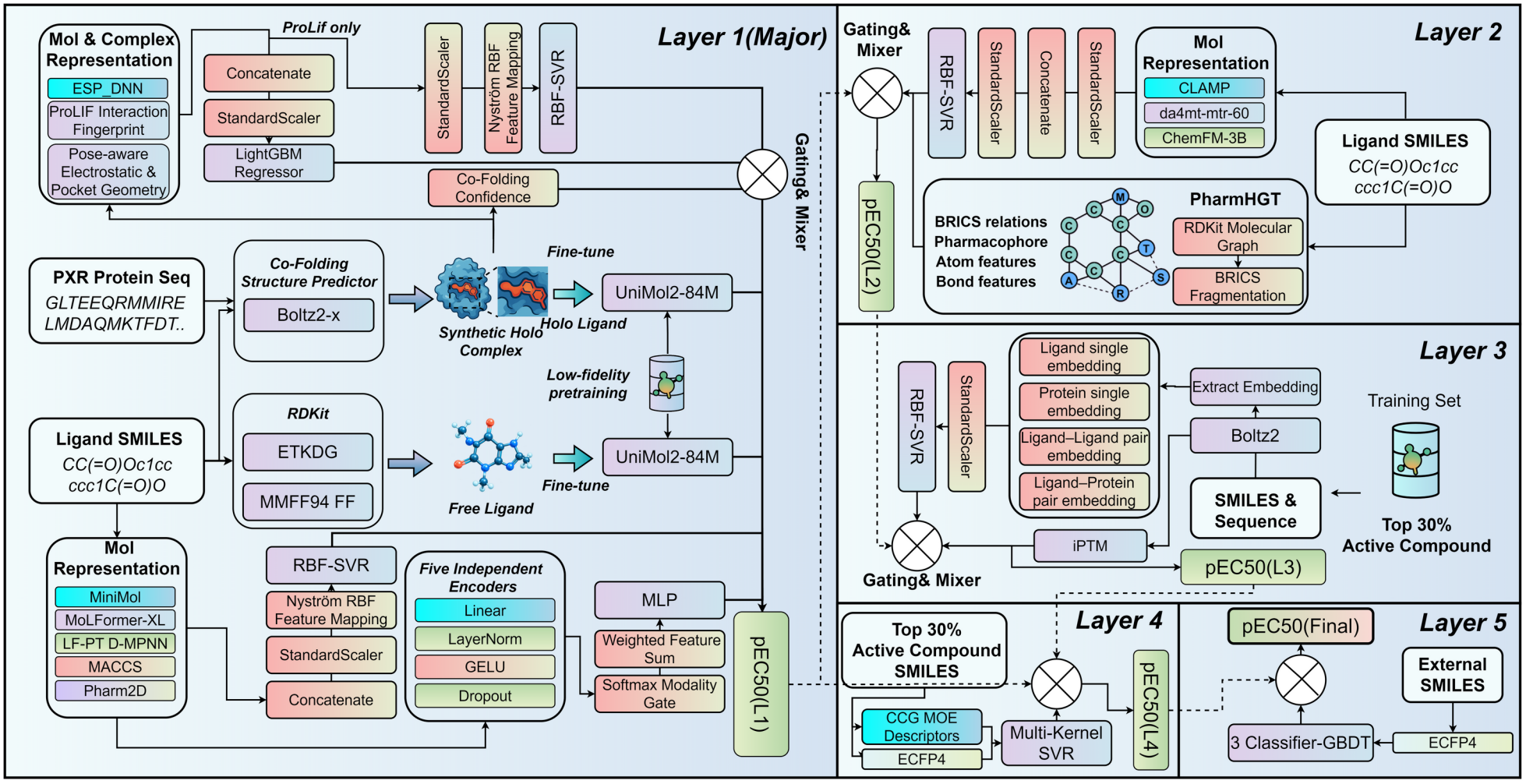
Five-layer architecture of PXR-Evo. Each layer updates the predicted PXR activity of a compound in pEC_50_ units. Crossed circles mark steps that combine predictions or adjust their weights. **L1** combines a Uni-Mol2 ensemble trained on free and predicted bound ligand conformations, a support vector regression (SVR) model, a gated multilayer perceptron and two auxiliary structural predictors. The auxiliary SVR uses ProLIF interaction fingerprints alone. LightGBM combines them with charge and pocket geometry features. Co-folding confidence controls the weights of both auxiliary predictors. **L2** adds predictions from an SVR model trained on pretrained molecular embeddings and a PharmHGT graph model. **L3** adds a predictor based on Boltz-2 complex embeddings, and **L4** adds one based on molecular fingerprints and descriptors. Both train on the most active 30% of eligible compounds and receive less weight at lower predicted activities. **L5** lowers the prediction by 0.200 only when the L4 prediction is below 4 and the screening classifier estimates an activity probability below 0.300.

Layer 1 (L1) establishes a base ensemble integrating two- and three-dimensional molecular representations with structure-derived features. L2 adds low-weight contributions from complementary molecular representations. L3 and L4 apply structure-based and descriptor-based expert adjustments, respectively, to address prediction errors in the high-activity range. L5 uses external classification signals to selectively calibrate low-activity predictions. Each layer from L2 onward takes the preceding layer’s prediction as its input and applies a targeted adjustment to it. The key modeling hypotheses and iterative refinements are described in following sections, with implementation details provided in Methods.

### Predictive Performance and Blind-test Validation

#### PXR-Evo ranks first in the Phase I interim evaluation

During Phase I, we collaborated with QSAR-Evo, pairing human-in-the-loop guidance with autonomous agent iterations to build a four-layer model (L1–L4) that combined diverse molecular representations with targeted adjustments for potent compounds. Submitted under the team name *AIDD-LiLab*, this Phase I version of PXR-Evo ranked first on the interim leaderboard, achieving an MAE of 0.400 in pEC_50_ prediction across all 513 blinded test compounds (Fig. 5a).^21^

**Figure 5:**
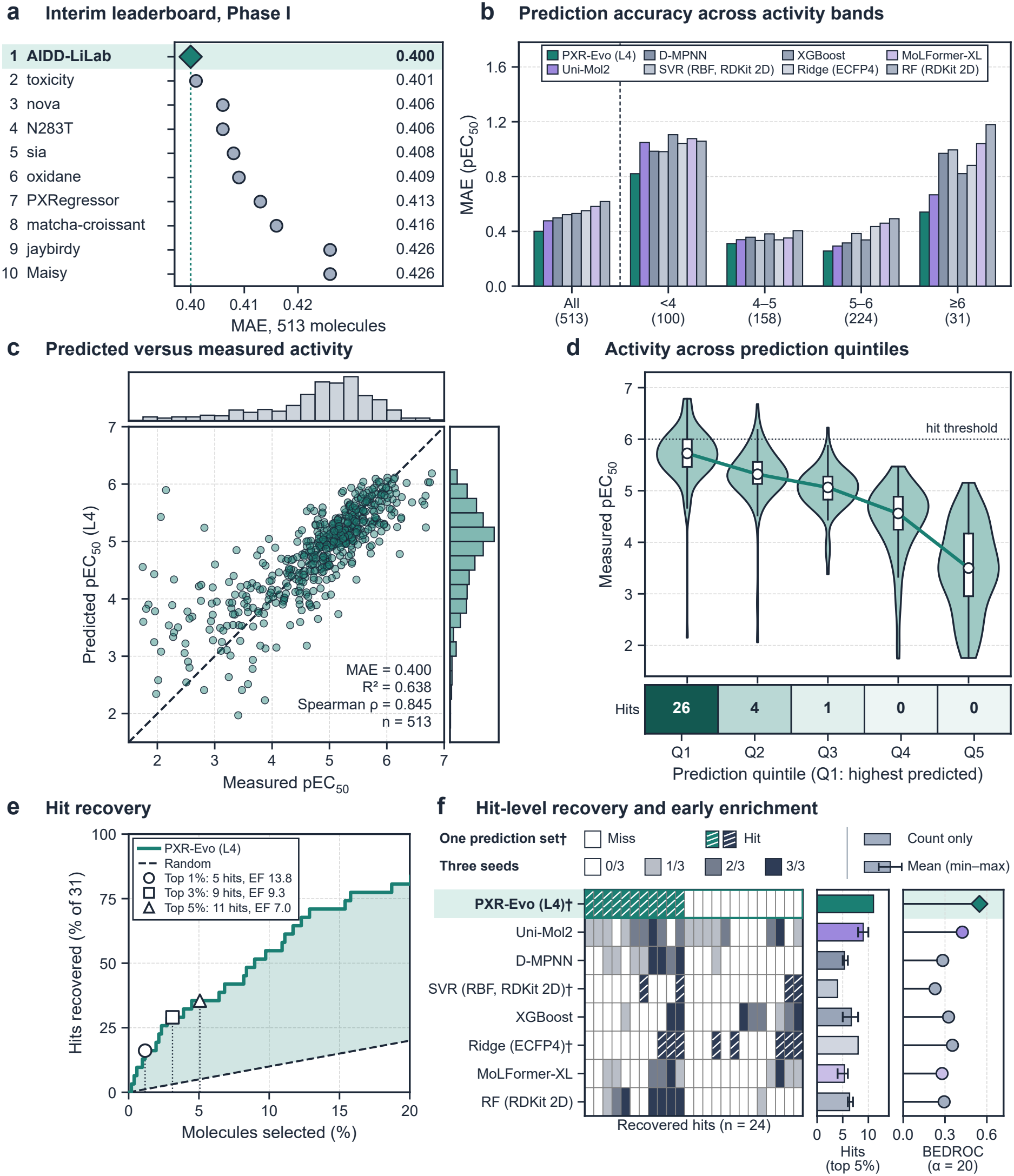
Phase I performance of PXR-Evo (L1–L4) on 513 compounds, including 31 hits with measured pEC_50_ *≥* 6. **a,** Interim top ten by mean absolute error (MAE). The diamond marks PXR-Evo (AIDD-LiLab). **b,** MAE overall and by measured activity, with group sizes below. **c,** Each point is one compound. The diagonal marks perfect agreement. Histograms show marginal distributions. **d,** Violins show measured activities by predicted quintile (Q1 highest). Boxes span the interquartile range, circles mark medians and the strip counts hits. **e,** Hit recovery versus random ranking (dashed). Markers indicate the top 6, 16 and 26 predictions. Enrichment factor (EF) is the selected hit fraction divided by 31/513. **f,** Each column represents one of the 24 hits recovered in at least one top-5% shortlist. Hatched cells indicate hits from a single prediction set (*†*). For models evaluated across three seeds, shading indicates recovery frequency, and error bars span the minimum and maximum hit counts. The rightmost panel shows BEDROC at *α* = 20.

To assess PXR-Evo’s accuracy across activity ranges, we benchmarked it against 17 commonly used QSAR baselines trained or fine-tuned on the same PXR dose-response training set and report results for seven representative models spanning distinct modeling approaches (Fig. 5b). Figure S2 presents the full comparison. These baselines included classical models based on molecular fingerprints and 2D descriptors (ridge regression ^26^, support vector regression (SVR)^27^, random forests ^28^, and XGBoost ^29^), a directed message-passing neural network (D-MPNN) ^7^, a pretrained chemical language model (MoLFormer-XL) ^30^, and a pretrained 3D conformation model (Uni-Mol2) ^31^. Overall, PXR-Evo reduced MAE by about 16% relative to the strongest individual baseline, Uni-Mol2, which achieved an MAE of 0.477 (Table 2). Stratifying errors by measured potency showed that MAE was lower for all models in the densely populated intermediate range of 4 *≤* pEC_50_ *<* 6, while baseline errors increased at both extremes. PXR-Evo achieved a lower MAE than all seven representative baselines in every activity band, with the largest margins below measured pEC_50_ 4 and at measured pEC_50_ of 6 or higher (Fig. 5b).

**Table 2:**
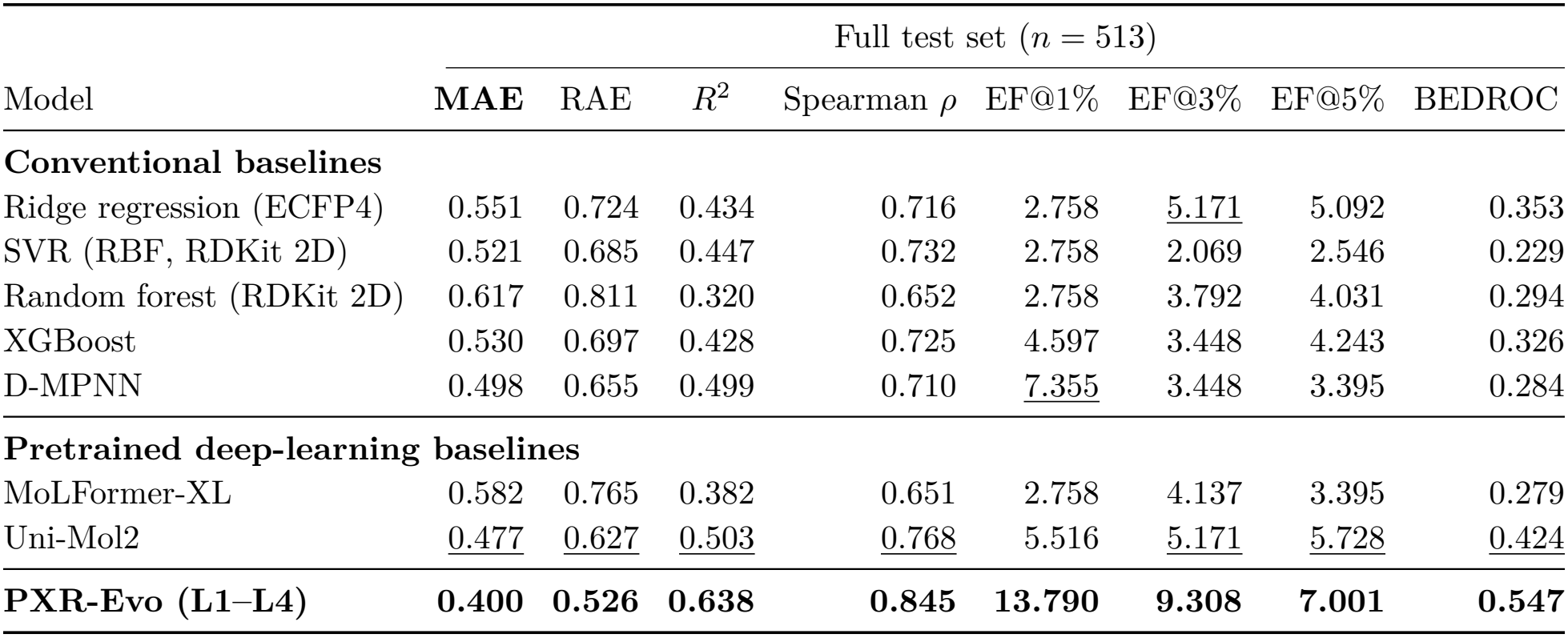
Phase I performance of the submitted PXR-Evo model and seven representative baselines on the full test set (*n* = 513). Hits were defined by measured pEC_50_ *≥* 6, and BEDROC used *α* = 20. RAE, relative absolute error; EF, enrichment factor at the indicated screening fraction. Stochastic baseline metrics were averaged across three seeds. The best value in each column is bold and the second-best is underlined.

Beyond error reduction, PXR-Evo translated accurate activity predictions into effective compound ranking and early hit enrichment (Fig. 5c–f). Across all 513 compounds, predictions agreed closely with measured activities, with a coefficient of determination (*R*^2^) of 0.638 and a Spearman correlation coefficient of 0.845 (Fig. 5c). Median measured pEC_50_ decreased across quintiles of predicted potency, from 5.725 in the highest-ranked group (Q1) to 3.500 in the lowest (Q5, Fig. 5d). Of the 31 experimental hits meeting OpenADMET’s potency cutoff of EC_50_ *≤* 1 *µ*M (equivalent to pEC_50_ *≥* 6), Q1 contained 26 and Q4 and Q5 contained none. ^20^ This activity gradient shows that the predicted ranking effectively discriminated compounds with different potency levels and concentrated hits among the highest-ranked compounds. Selecting only the top 5% by predicted potency, 26 of the 513 compounds, recovered 11 of the 31 hits, an enrichment factor (EF) of 7.0 relative to random selection (Fig. 5e). At the same screening depth, the seven individual baselines recovered 4–10 hits per run (Fig. 5f). Across the full ranking, PXR-Evo also achieved a Boltzmann-enhanced discrimination of receiver operating characteristic (BEDROC) score of 0.547 at *α* = 20, compared with 0.229 to 0.424 for the single baselines (Fig. 5f and Table 2).^32^ Together, these Phase I results show that the model developed by pairing human domain guidance with autonomous agent iteration in QSAR-Evo achieved low prediction error and strong early hit enrichment in a prospective evaluation, supporting compound prioritization when experimental testing capacity is limited.

#### PXR-Evo achieves top-tier performance in the Phase II final evaluation

Following the release of Set 1 labels at the start of Phase II, we continued collaborating with QSAR-Evo to analyze prediction errors and explore further modeling strategies, resulting in the introduction of a fifth layer (L5) that selectively calibrates low-activity predictions. On the withheld Set 2 (*n* = 260), the resulting PXR-Evo model (submitted as *AIDD-LiLab*) ranked second overall and first among the 96 submissions declaring no proprietary data use, with the only higher-ranking entry relying on proprietary training data (Fig. 6a,b). ^22,33^ In the official evaluation across 1,000 bootstrap resamples, PXR-Evo placed in the highest significance tier (tier 1 of nine), achieving a mean MAE of 0.409 *±* 0.028 and a Spearman correlation of 0.825 *±* 0.028. To compare PXR-Evo with individual QSAR predictors, we evaluated all models on the complete Set 2 without bootstrap resampling. PXR-Evo achieved an MAE of 0.410 and a Spearman correlation of 0.826, representing a 12.5% reduction in MAE relative to the strongest individual baseline, Uni-Mol2 (MAE = 0.468) (Table 3).

**Figure 6:**
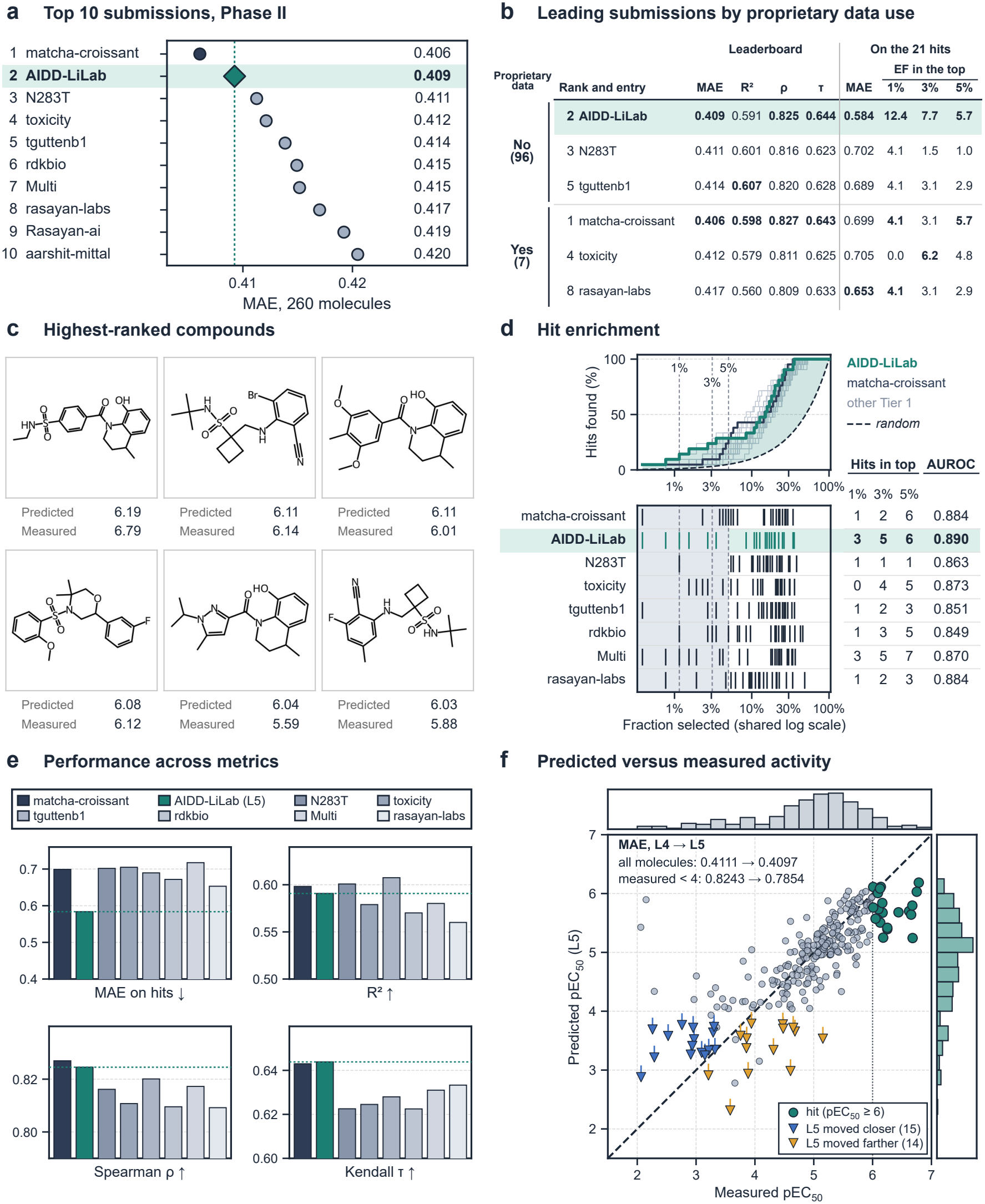
Phase II performance of PXR-Evo (L1–L5) on 260 Set 2 compounds, including 21 hits with measured pEC_50_ *≥* 6. **a,** Top ten submissions by mean absolute error (MAE). The diamond marks AIDD-LiLab. Ranks in **a** and **b** were recalculated after excluding our alternative submission. **b,** Top three submissions per group by declared proprietary data use. Group sizes include all official submissions. Bold marks the best values per group. Enrichment factors compare selected hit fractions with 21/260. **c,** Top six compounds by predicted pEC_50_, ordered left to right by row. **d,** Hit recovery curves and hit positions (ticks) share a logarithmic rank axis, so random recovery appears curved. The table gives cumulative hits through ranks 3, 8 and 13 and area under the ROC curve. **e,** Hit MAE, full-set rank correlations and *R*^2^ for the eight entries in d. Dotted lines mark PXR-Evo. Axes are truncated. **f,** Teal circles mark hits. Lines connect L4 and L5 predictions. Blue and gold triangles mark decreased and increased absolute errors, respectively. Leaderboard metrics are bootstrap means. Hit metrics use submitted predictions.

**Table 3:** Phase II performance of the submitted PXR-Evo model and seven representative baselines on Set 2 (*n* = 260). Baselines were retrained on the competition training set augmented with Set 1; PXR-Evo was evaluated from its saved competition predictions. Hits were defined by measured pEC_50_ *≥* 6, and BEDROC used *α* = 20. RAE, relative absolute error; EF, enrichment factor at the indicated screening fraction. Stochastic baseline metrics were averaged across three seeds. The best value in each column is bold and the second-best is underlined.

|  | Set 2 (*n* = 260) |  |  |  |  |  |  |  |
| Model | **MAE** | RAE | *R*<sup>2</sup> | Spearman *ρ* | EF@1% | EF@3% | EF@5% | BEDROC |
|---|---|---|---|---|---|---|---|---|
| **Conventional baselines** |  |  |  |  |  |  |  |  |
| Ridge regression (ECFP4) | 0.534 | 0.739 | 0.413 | 0.699 | 4.127 | 3.095 | 3.810 | 0.303 |
| SVR (RBF, RDKit 2D) | 0.506 | 0.702 | 0.410 | 0.711 | 0.000 | 1.548 | 1.905 | 0.197 |
| Random forest (RDKit 2D) | 0.573 | 0.793 | 0.340 | 0.687 | 4.127 | 3.611 | 2.857 | 0.280 |
| XGBoost | 0.500 | 0.693 | 0.435 | 0.719 | 5.503 | 3.611 | 2.857 | 0.304 |
| D-MPNN | 0.529 | 0.734 | 0.404 | 0.636 | 4.127 | 1.548 | 1.587 | 0.167 |
| **Pretrained deep-learning baselines** |  |  |  |  |  |  |  |  |
| MoLFormer-XL | 0.510 | 0.707 | 0.445 | 0.684 | 2.751 | 3.611 | 3.175 | 0.282 |
| Uni-Mol2 | 0.468 | 0.649 | 0.519 | 0.781 | 2.751 | 4.643 | 3.810 | 0.354 |
| **PXR-Evo (L1–L5)** | **0.410** | **0.568** | **0.589** | **0.826** | **12.381** | **7.738** | **5.714** | **0.508** |

Beyond competitive overall ranking, PXR-Evo also achieved strong early hit enrichment. Among the three leading submissions that declared no proprietary data use, PXR-Evo had the lowest hit MAE and the highest enrichment at each reported cutoff (Fig. 6b). The four highest-ranked compounds were all confirmed experimental hits, with measured pEC_50_ values from 6.01 to 6.79. The fifth- and sixth-ranked compounds had measured values of 5.59 and 5.88, respectively (Fig. 6c). Within the top 1%, 3%, and 5% of predictions, PXR-Evo recovered 3, 5, and 6 of the 21 experimental hits (measured pEC_50_ *≥* 6), respectively, with all three top-1% candidates confirmed active. Of the eight submissions compared, PXR-Evo achieved the highest area under the receiver operating characteristic curve (AUROC 0.890, Fig. 6d). Extending selection to the top 20% of predictions (52 compounds) captured 76.9% of the experimentally measured top 10% and 66.0% of the top 20% activity groups (SI Section S5.4). PXR-Evo also achieved substantially lower MAE on the 21 hits than the other seven submissions, with comparable *R*^2^ and rank correlations across Set 2 (Fig. 6e). Together, these comparisons indicate that PXR-Evo maintained competitive overall ranking while achieving lower prediction error on potent compounds and strong early hit enrichment under tight screening budgets.

To isolate the contribution of L5, we compared Phase I (L1–L4) and Phase II (L1–L5) predictions on the same Set 2 compounds (Fig. 6f). Adding L5 reduced MAE on low-activity compounds with measured pEC_50_ *<* 4 from 0.824 to 0.785 and nudged overall Set 2 MAE from 0.411 to 0.410, while leaving predictions for all 21 experimental hits unchanged and rank correlations virtually unaffected. Collectively, these results demonstrate that pairing human-in-the-loop diagnosis with autonomous agent refinement in QSAR-Evo delivers targeted error calibration and competitive virtual screening performance without proprietary training data.

### Evidence-guided QSAR Model Evolution

Beyond predictive performance, we examined how effective modeling strategies emerged through evidence-guided scientific exploration with QSAR-Evo. We present three complementary case studies from the development of PXR-Evo, illustrating how scientific literature, researcher expertise and empirical feedback informed the formulation, evaluation and refinement of modeling hypotheses.

#### Scientific knowledge informs task-specific modeling hypotheses

The OpenADMET PXR activity dataset was generated through a two-tier screening strategy, with primary screening at fixed concentrations (10 and 30 *µ*M) followed by eight-point dose-response characterization of selected compounds. ^20^ Primary screening covered a substantially larger number of compounds but provided only indirect information on compound potency, whereas dose-response characterization enabled the estimation of pEC_50_ values for a smaller set of compounds (Table 4). For the activity prediction task, we treated the primary screening measurements as low-fidelity (LF) data and the dose-response-derived pEC_50_ values as high-fidelity (HF) data.

**Table 4:** PXR assay datasets and their roles in model development. Counts are distinct SMILES strings within each dataset. External assay counts refer to the pretraining pool.

| Dataset | *n* | Assay readout | Modeling role |
|---|---|---|---|
| **OpenADMET challenge** |  |  |  |
| PXR dose–response | 4,140 | Reporter pEC<sub>50</sub> | Target regression |
| PXR-null counter-screen | 2,859 | Reporter pEC<sub>50</sub> in PXR-null cells | Screening for nonspecific responses |
| Screen-derived pretraining set | 10,875 | Single-dose response (log<sub>2</sub> fold change) | Auxiliary potency estimation, with measured labels retained for exact SMILES matches |
| **External PXR assays** |  |  |  |
| PubChem AID 1346982 | 6,746 | AC<sub>50</sub> and activity calls | Auxiliary pretraining and separate classifier training |
| PubChem AID 1346985 | 709 | AC<sub>50</sub> and activity calls | Auxiliary pretraining |
| ChEMBL PXR assays | 1,861 | Potency endpoints, including EC<sub>50</sub> and IC<sub>50</sub> | Auxiliary pretraining |

To investigate whether the more abundant LF data could improve HF potency prediction, the agents reviewed the literature collection curated by our research team and identified a study by Buterez et al. ^34^ demonstrating the utility of transfer learning in multi-fidelity molecular property prediction. Inspired by this study, the agents hypothesized that knowledge learned from single-dose screening data could be transferred to the target dose-response prediction task. Their initial proposal was to pretrain a molecular encoder on LF labels, freeze the encoder and train a downstream predictor on HF labels.

An analysis of the PXR datasets provided empirical support for exploring this hypothesis. After exclusion of the positive control, mean screening response was positively correlated with experimental pEC_50_ across 2,734 shared compounds, with a Spearman correlation coefficient of 0.523 (Fig. 7a). The LF screening dataset also covered Bemis–Murcko scaffolds absent from the HF training set (Fig. S1a). These observations suggested that LF data could provide both complementary activity information and broader chemical-space coverage for HF potency prediction. However, the differences between the two experimental endpoints raised the question of how best to transfer and adapt knowledge learned from LF data.

**Figure 7:**
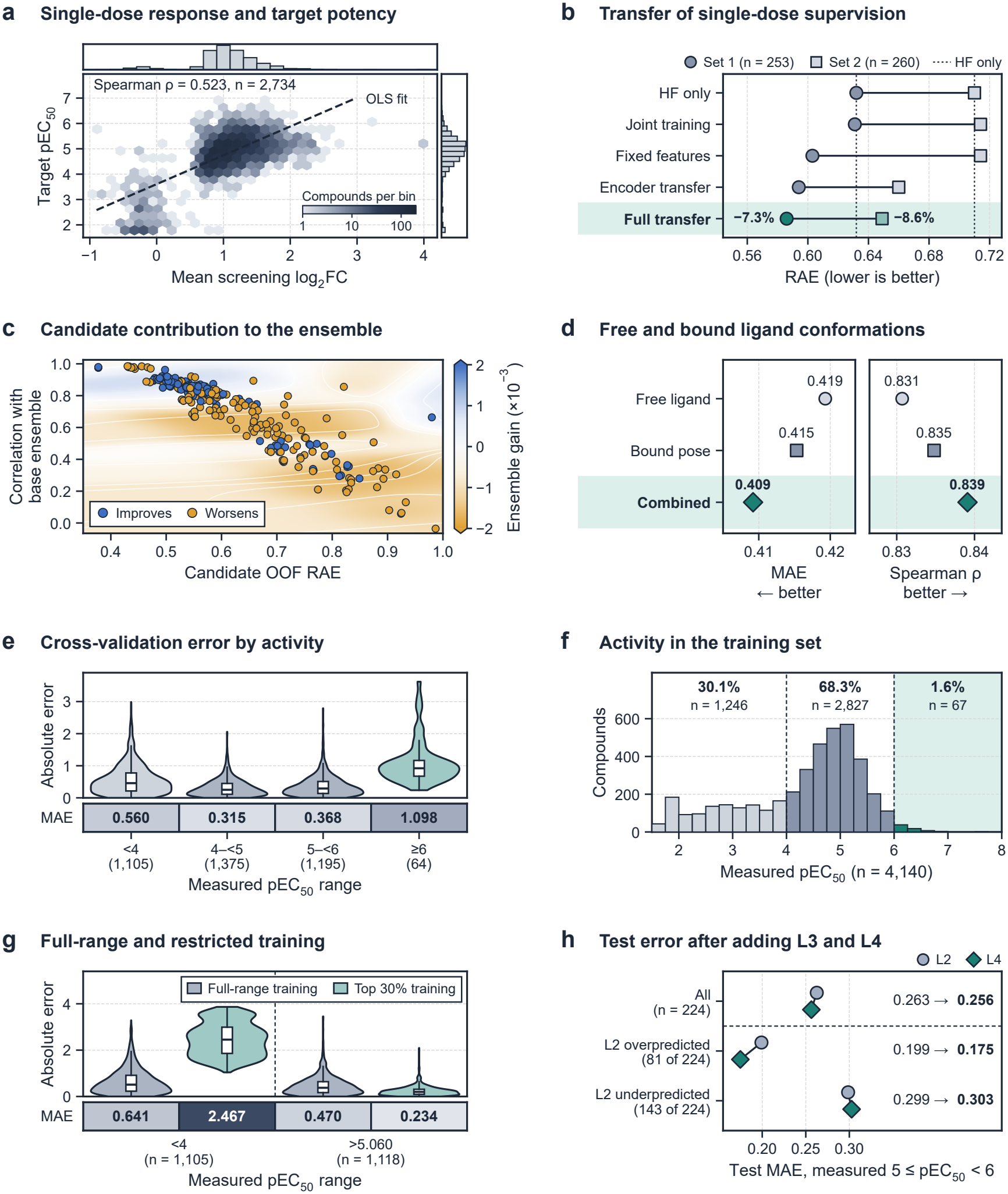
Evidence guiding PXR-Evo development. **a,** Single-dose response versus potency for 2,734 shared compounds. Darker hexagons indicate higher counts. The dashed line shows the least-squares fit. **b,** D-MPNN relative absolute error (RAE). Percentages compare full transfer with dose–response training alone. **c,** Each point represents one candidate predictor, positioned by its out-of-fold (OOF) RAE and prediction correlation with the base ensemble in d. Candidates were added individually at 5% weight and evaluated on 513 compounds. Blue and orange indicate decreases and increases in ensemble RAE, respectively. Background shading shows the local mean RAE reduction from Gaussian kernel smoothing over all 309 candidates, including 14 with OOF RAE above 1. **d,** Set 1 results for Uni-Mol2 predictors using free and predicted bound conformations and their equal-weight ensemble. **e,** Absolute validation errors by activity for 3,739 compounds. **f,** Training distribution with pEC_50_ *≥* 6 shaded. **g,** Structure-based predictors trained on all eligible compounds or the most active 30% and evaluated on matched compounds. In e and g, violins show error distributions, boxes span the interquartile range, lines mark medians and strips give mean absolute error (MAE). **h,** L2 and L4 test MAE for 5 *≤* pEC_50_ *<* 6, grouped by L2 error direction.

To investigate this question, the agents compared five training strategies using a shared D-MPNN architecture, fold assignments and hyperparameters. These comprised HF-only training, joint HF/LF training and three transfer learning strategies: fixed-feature reuse, encoder fine-tuning and full-model fine-tuning. The three transfer strategies differed in whether the pretrained molecular encoder was adapted and whether the pretrained prediction head was retained and fine-tuned. Joint training did not produce consistent gains over HF-only training, and the initially proposed fixed-feature strategy improved performance on Set 1 but not on Set 2. Encoder transfer reduced relative absolute error (RAE) from 0.632 to 0.594 on Set 1 and from 0.710 to 0.660 on Set 2. Full-model fine-tuning achieved the lowest RAE among the five configurations on both subsets, reaching 0.586 on Set 1 and 0.649 on Set 2 (Fig. 7b). These findings suggest that the effectiveness of multi-fidelity learning depends not only on the availability of auxiliary activity data but also on how the learned knowledge is transferred and adapted to the target task. In PXR-Evo, the agents further expanded LF supervision to include external PXR activity records from PubChem ^35^ and ChEMBL^36^ and implemented LF pretraining followed by HF fine-tuning in the Uni-Mol2-based predictors. This case illustrates how QSAR-Evo leveraged existing scientific knowledge to formulate a task-specific modeling hypothesis and explored alternative implementations through computational experimentation.

#### Human expertise guides modeling strategy exploration and selection

In QSAR-Evo, researchers can guide model development by proposing domain-specific hypotheses, reviewing findings and refining strategy selection criteria. Researcher guidance can be preserved in research memory and retrieved by agents to inform subsequent iterations.

During PXR-Evo development, the agents initially prioritized candidate predictors with the strongest out-of-fold (OOF) validation scores, but these candidates did not consistently improve ensemble performance on the live leaderboard, which evaluated predictions on Set 1. In response to this discrepancy, we asked the agents to consider both standalone predictive accuracy and predictive complementarity with the existing ensemble. ^37^ Guided by this two-metric principle, the agents developed a practical screening strategy that prioritized model candidates with an OOF RAE below 0.60 and prediction correlations of 0.85–0.90 with the existing ensemble. They tested candidates individually through low-weight integration or targeted replacement, retaining modifications only when live leaderboard error decreased. This selection strategy guided successive rounds of ensemble construction throughout the development of PXR-Evo.

A retrospective analysis of 309 candidate predictors, each incorporated at a 5% weight to an equal-weight ensemble of two Uni-Mol2 predictors trained on free and predicted bound ligand conformations, supported the effectiveness of this selection strategy (Fig. 7c). Of the 57 candidates satisfying the screening criteria, 47 (82%) reduced ensemble RAE on the 513 test compounds, compared with 133 of all 309 candidates (43%). Expanding the correlation window to 0.84–0.92 while retaining the OOF RAE threshold identified 100 candidates, of which 84% improved ensemble performance, whereas only 23% of the remaining 209 candidates improved the ensemble. Among candidates with OOF RAE below 0.60, only 22% of those with correlations above 0.92 and 27% of those with correlations below 0.84 improved ensemble performance. A more restrictive screen requiring OOF RAE below 0.55 and a maximum prediction correlation below 0.85 with the reference ensemble components identified only 19 of the 309 candidates, of which 32% reduced test RAE, compared with 43% of all candidates without screening. Together, these findings illustrate how agents can translate researcher expertise into effective model selection strategies that balance standalone predictive accuracy and predictive complementarity.

Researchers also guided representation exploration by proposing domain-specific hypotheses. Inspired by the recent GatorAffinity study, which demonstrated the utility of co-folded protein–ligand complexes for binding affinity prediction, ^38^ we hypothesized that ligand conformations extracted from predicted PXR–ligand complexes would capture bound-state geometry missed by free-ligand conformers. To test this hypothesis, the agents trained two Uni-Mol2 predictors with identical architectures on free and predicted bound conformations. Although the bound-conformation predictor had a higher OOF RAE than the free-conformation predictor (0.435 compared with 0.383), it achieved a lower MAE on Set 1 during Phase I evaluation (0.415 compared with 0.419). Simply averaging the predictions of the two models further reduced Set 1 MAE to 0.409, supporting their complementarity (Fig. 7d). Together, these cases show how human expertise anchors autonomous exploration in domain intuition and generalization principles so that principled selection rules and physically grounded hypotheses are pursued even when initial validation scores appear unfavorable.

#### Empirical feedback drives hypothesis refinement and model evolution

In QSAR-Evo, empirical feedback from computational experiments guides iterative model evolution by testing and refining modeling hypotheses. The agents use these diagnostic findings to question initial assumptions, design targeted follow-up tests and refine their modeling strategies.

After establishing L2 in PXR-Evo, the agents analyzed cross-validation prediction errors across activity ranges. Prediction errors were larger for compounds with low or high measured activities than for those with intermediate activities (Fig. 7e). In the training set, 68.3% of compounds had measured pEC_50_ values from 4 to below 6, 30.1% fell below 4 and only 1.6% reached 6 or higher (Fig. 7f). Similar distribution-dependent prediction errors have been reported in protein–ligand binding affinity prediction, particularly in affinity ranges underrepresented in the training data. ^39,40^ Given the underrepresentation of highly active compounds, the agents hypothesized that training specialized predictors on the most active 30% of eligible compounds (measured pEC_50_ above 5.06) could improve predictions in the high-activity range. They trained two specialized support vector regression (SVR) models on this subset. The structure-based predictor used the pooled Boltz-2 complex embeddings, and the descriptor-based predictor combined extended-connectivity fingerprints (ECFP4) with Molecular Operating Environment (MOE) descriptors (see Methods).

To assess the effect of restricted training, the agents compared the specialized structure-based predictor with its counterpart trained on the full activity range, evaluating both on the same held-out compounds. Restricted training reduced OOF MAE from 0.470 to 0.234 for compounds above the top-30% training cutoff, but increased it from 0.641 to 2.467 for those with measured pEC_50_ below 4 (Fig. 7g). To exploit the improved predictive accuracy in the high-activity range while limiting errors in the low-activity range, the agents introduced activity-dependent weighting, reducing the contributions of the specialized predictors at lower predicted activities. They incorporated the structure-based predictor in L3 and the descriptor-based predictor in L4 (see Methods). Across Sets 1 and 2, the addition of L3 and L4 reduced MAE from 0.263 to 0.256 for the 224 compounds with measured pEC_50_ from 5 to below 6. The improvement was concentrated among the 81 compounds whose activity L2 initially overestimated, with MAE decreasing from 0.199 to 0.175 (Fig. 7h).

When Set 1 labels became available in Phase II, we found that L4 exhibited a prediction bias for compounds with measured pEC_50_ below 4. The model predictions were on average 0.564 pEC_50_ units above the measured values for these compounds. The agents initially considered applying a downward correction to all predictions below a fixed threshold. However, low predicted activity does not necessarily indicate overestimation, and a uniform downward correction could exacerbate existing underprediction. To obtain complementary evidence for identifying compounds likely to be inactive, the agents trained a gradient boosting classifier using ECFP4 fingerprints and external PXR screening data from PubChem ^35^. The resulting L5 applied a downward correction only when both L4 and the classifier indicated low activity.

Across the 84 compounds in Sets 1 and 2 with L4-predicted pEC_50_ below 4, L5 achieved an MAE of 0.650 compared with 0.669 under a uniform downward correction applied to all 84 predictions (Table S5). Among the compounds selected for correction, L4 had overestimated activity by an average of 0.260 pEC_50_ units, whereas it had underestimated activity by an average of 0.145 units for those left unadjusted. For compounds with measured pEC_50_ below 4, L5 reduced MAE on both Set 1 (SI Section S5.2) and the withheld Set 2, with MAE decreasing from 0.824 to 0.785 on the latter (Fig. 6f). Together, the development of L3–L5 illustrates how agents in QSAR-Evo translated empirical diagnostics into activity-specific modeling strategies and refined the conditions under which these strategies were applied.

### Autonomous QSAR model evolution

Beyond human–AI collaborative model development, we investigated whether QSAR-Evo could improve QSAR models through autonomous research iterations from a single initial instruction, without further researcher guidance. We compared QSAR-Evo in Auto mode with the general-purpose Codex command-line agent using two LLM backbones, GPT-6.1 Sol and GPT-5.6 Luna. Both systems received the same PXR development data and initial instruction. We ran each configuration three times without further researcher guidance and evaluated the saved predictions on the withheld Set 2 after each run. Both systems ran under the same access filters, which kept Set 2 labels outside the workspace and blocked the challenge websites, the leaderboard, and published challenge solutions, whenever network access was enabled. The experimental protocol is described in SI Section S7.

Across 20 autonomous iterations, QSAR-Evo steadily reduced mean Set 2 MAE from 0.568 to 0.450 with GPT-6.1 Sol and from 0.587 to 0.477 with GPT-5.6 Luna, reaching Tier 2 and Tier 3 on the MAE significance-tier scale of the final leaderboard, respectively (Fig. 8a). Although Codex achieved a lower MAE at the first checkpoint with both LLMs, its subsequent improvement quickly stalled. By contrast, QSAR-Evo’s research-trace system retained modeling hypotheses and experimental outcomes across iterations so that agents could build systematically on verified findings when planning subsequent experiments. As a result, QSAR-Evo overtook Codex by iteration 3 with both LLMs and maintained its lead through the final checkpoint, achieving substantially lower final MAEs than Codex with GPT-6.1 Sol (0.450 compared with 0.489, Tier 3) and GPT-5.6 Luna (0.477 compared with 0.521, Tier 4), alongside higher *R*^2^ and Spearman rank correlation (Fig. 8b,c).

**Figure 8:**
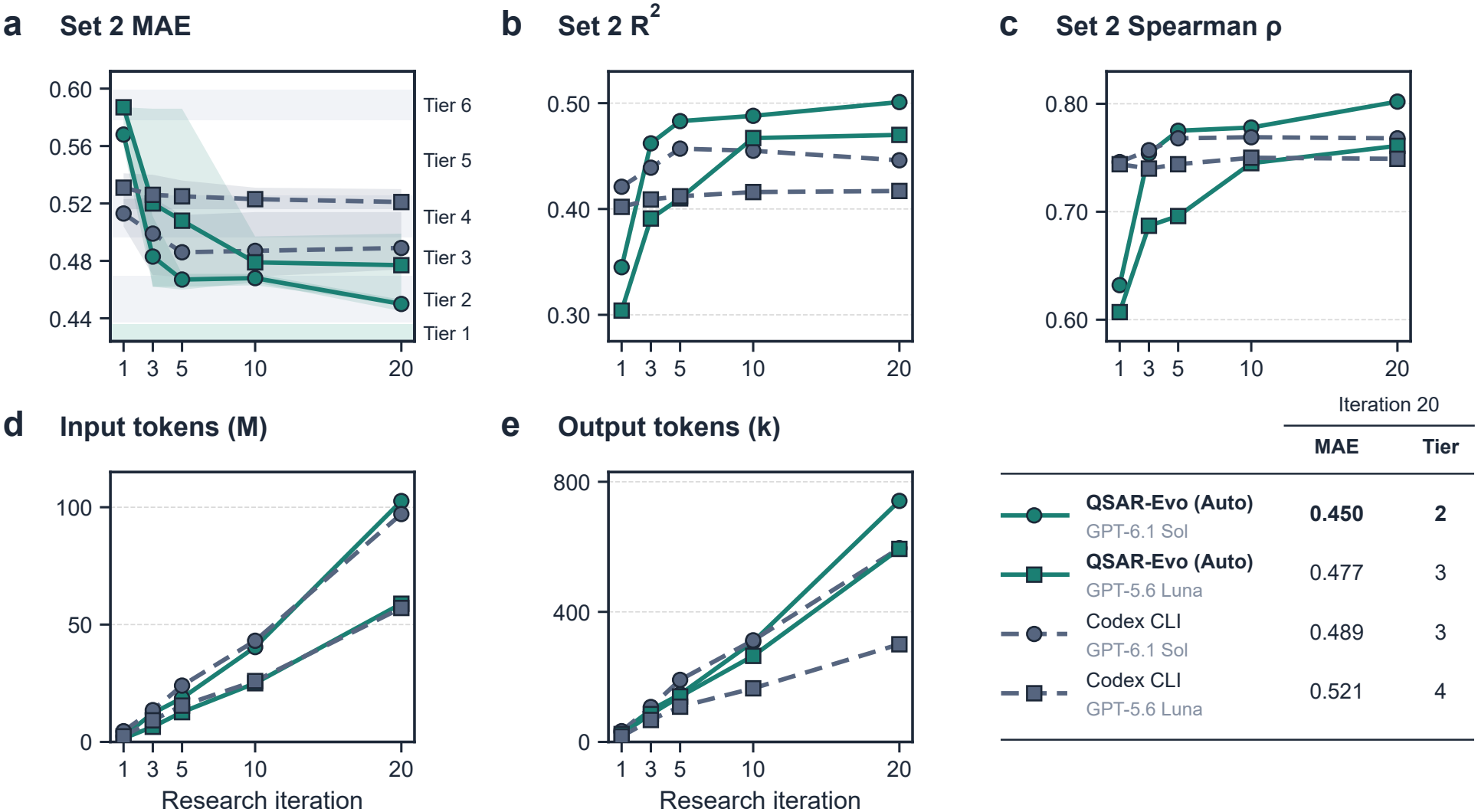
Autonomous model development on the 260 withheld Set 2 compounds. Solid teal lines show QSAR-Evo in Auto mode and dashed blue lines show the Codex command-line agent. Circles denote GPT-6.1 Sol and squares denote GPT-5.6 Luna. Each point is the mean of three runs. The horizontal axis marks QSAR-Evo iterations 1, 3, 5, 10 and 20. Each Codex checkpoint is the first saved model to reach the cumulative main-model token count of the first QSAR-Evo run with the same language model. **a,** Mean absolute error (MAE). Shading around each line spans the minimum and maximum across runs. Horizontal bands show the MAE ranges corresponding to significance tiers on the final competition leaderboard. The key reports the mean MAE and corresponding tier at iteration 20. **b,c,** Coefficient of determination (*R*^2^) and Spearman rank correlation, respectively. Higher values indicate better performance. **d,e,** Cumulative input tokens in millions and output tokens in thousands, respectively.

The final MAE differences between QSAR-Evo and Codex (0.039 with GPT-6.1 Sol and 0.044 with GPT-5.6 Luna) exceeded the differences between the two LLMs within either system (0.027 and 0.032). In particular, QSAR-Evo with GPT-5.6 Luna achieved a lower MAE than Codex with GPT-6.1 Sol. Together, the consistent gains across both LLMs demonstrate that dedicated research orchestration enables QSAR-Evo to sustain QSAR model refinement without continued researcher guidance.

## Discussion

QSAR modeling establishes quantitative relationships between molecular structures and biological activities. By guiding chemical space exploration, compound prioritization and iterative molecular optimization, QSAR models support data-driven decision-making in drug discovery and accelerate the design–make–test–analyze cycle. ^5^ However, the predictive utility of QSAR models depends on identifying modeling strategies appropriate to the available experimental data and intended application, a non-trivial process that requires interdisciplinary expertise, iterative exploration and empirical evaluation. ^7^ To address this challenge, we developed QSAR-Evo, a general-purpose agentic research framework for QSAR model development that supports hypothesis formulation, computational experimentation and iterative refinement of modeling strategies informed by accumulated evidence. Beyond predefined workflows and toolsets, the framework enables sustained scientific exploration in which modeling strategies can emerge and evolve through iterative scientific investigation.

The OpenADMET PXR blind challenge provided a real-world evaluation of the practical utility of this research approach. PXR-Evo, developed through human–AI collaboration with QSAR-Evo, ranked first in the Phase I interim evaluation and second overall in the Phase II final evaluation, while ranking first among submissions declaring no proprietary data use. ^21,22^ These results demonstrate that iterative model development with QSAR-Evo can yield top-performing QSAR models in a real-world prediction setting.

Beyond predictive performance, the development of PXR-Evo provides empirical support for several key research capabilities of QSAR-Evo. The case studies demonstrate how agents can leverage open-world knowledge to formulate task-specific hypotheses, incorporate researcher expertise to guide modeling decisions, and use empirical feedback to identify methodological limitations and refine proposed strategies. To maintain continuity across research iterations, the provenance-aware research memory of QSAR-Evo is designed to link hypotheses, experimental findings and modeling decisions to their supporting evidence, facilitating subsequent reassessment and reuse.

The autonomous experiments further show that QSAR-Evo could sustain model improvement without continued researcher guidance, achieving greater reductions in mean MAE than the general-purpose Codex agent with both LLMs. These findings highlight the advantages of a dedicated agentic research architecture over a general-purpose coding agent for sustained and iterative QSAR model development. Together with the collaborative development of PXR-Evo, these results highlight the flexibility of QSAR-Evo in accommodating different levels of researcher involvement in scientific investigation.

Despite these advantages, several limitations remain. First, although the PXR blind challenge provided a rigorous prospective evaluation in a real-world prediction setting, our empirical studies focused primarily on a single target. Future work will focus on evaluating the generalizability of QSAR-Evo across diverse targets, assay modalities, and data range. Second, developing robust evaluation protocols and informative metrics to mitigate overfitting while enabling more efficient iterative model development remains an important research challenge. Third, the best Auto configuration matched Tier 2 by mean Set 2 MAE on the tier scale defined by the OpenADMET PXR organizers for the final leaderboard, where the researcher-guided PXR-Evo submission ranked in Tier 1. ^22^ Future work will focus on further enhancing its autonomous research capabilities to enable the development of predictive models that match or potentially surpass those developed with human expert guidance.

In conclusion, our findings suggest that agentic AI can effectively contribute to computational drug discovery beyond the automation of established workflows, by enabling sustained exploration, evaluation and refinement of scientific hypotheses and modeling strategies. By integrating human expertise, open-world scientific knowledge and evidence from computational experiments, QSAR-Evo offers a flexible approach to QSAR model development that can extend beyond the knowledge and methodological preferences of individual researchers. The leading predictive performance achieved in an independent prospective blind evaluation provides empirical support for the practical utility of this approach. We envision QSAR-Evo as a powerful agentic research framework for advancing QSAR modeling and accelerating drug discovery.

## Acknowledgments

This work was supported in part by the University of Florida (UF Startup Fund, UF Health Cancer Institute Pilot Grant #CAT-2026-20, and UF-NVIDIA Artificial Intelligence and Complex Computational Research Award to Y. L., UF Artificial Intelligence and Informatics Research Institute Seed Fund to G. S., and Nicholas Bodor Professorship Fund to C. L.), National Institutes of Health (R21EB037868 to Y. L.), and DOD/CDMRP HT9425-24-1-0028 to C. L..

## Competing Interests

The authors declare no competing interests.

## Methods

### QSAR-Evo Architecture and Research Workflow

QSAR-Evo organizes agents with distinct responsibilities for computational research involving model training, validation, and result analysis in a human-in-the-loop workflow, with researchers defining goals and key choices. The ORCHESTRATOR agent maintains the overall research context from current goals, resource conditions, human input, and agent outputs. It assigns tasks to specialist subagents and provides relevant evidence. Each subagent follows role instructions in an independent context and returns all results to the ORCHESTRATOR agent. Keeping each context short and role-specific helps because LLMs use information in long inputs unreliably.^41,42^ Figure 1b shows how the ORCHESTRATOR coordinates the specialist agents.

The IDEA agent (strategy design) retrieves evidence from a user-curated literature library and through targeted web searches. The EXECUTE agent (experiment execution) implements and runs experiments, saving artifacts and run manifests. The EXECUTE agent also receives the required data and execution constraints. Experiments run in the desktop application’s execution sandbox, with configurable filesystem permissions and tool-approval policies. The EVALUATE agent (result evaluation) recalculates metrics from saved artifacts, compares candidates under predefined conditions, and proposes research questions for the next iteration. Evaluation is kept apart from execution because LLMs correct their own reasoning poorly without external feedback and favor their own outputs when evaluating. ^43,44^

To verify key results and accumulate reusable research findings, QSAR-Evo also invokes the REPRODUCE agent (run verification) and the CURATOR agent (knowledge curation) as research progresses. The REPRODUCE agent reruns experiments from the original manifests and reports consistency and discrepancies, and any resulting method changes are implemented by the EXECUTE agent. The CURATOR agent synthesizes experiments across iterations and human input around the current question, recording the basis and scope of conclusions, reasons for stopping, and unresolved questions for subsequent method design.

### Research-trace Memory

Reusing research judgments requires recovering their supporting evidence across session discussions, experimental results, and related files. To this end, we developed research-trace, a recording and memory management system for computational research. Automatic capture programs (hooks) record session messages and tool activities and retain the relevant file references (Fig. 2). An LLM-based background component (Recorder) then combines batches of this material with retrieved memory and pending human corrections. It organizes them into structured records of findings, decisions, and supporting evidence by research question. The local program validates each record’s format and reference links before saving it to the memory service. Each record forms a node in this research memory graph. Records are organized by project and topic, may link to the earlier finding on which they build, and retain related files as evidence links.

Generated summaries often contain content unsupported by their sources, in news and dialogue alike. ^45,46^ Nodes organized by Recorder therefore enter a pending-review state. Researchers can check the evidence and confirm or modify a node, and the memory service retains revision histories so that human edits are preserved in subsequent updates. Subsequent agents can obtain topic-relevant memory or retrieve records and evidence for specific questions, and the CURATOR agent can synthesize these records into reusable findings for the current question.

### Auto Mode for QSAR Model Development

QSAR-Evo is provided as a desktop application designed so that researchers can develop QSAR models from their own data through conversation, without writing code or configuring training pipelines. The application runs the agents and research-trace on the researcher’s computer and works with any model service that offers an OpenAI-style or Anthropic-style application programming interface. To accommodate confidential experimental activity data that cannot be shared with external model services, the application also supports connections to locally deployed LLMs.

In Auto mode, researchers can define their studies entirely through natural-language interactions with the agents. The agents seek clarification as needed regarding research objectives, available data, prediction endpoints and intended model use. Evaluation metrics and execution limits are confirmed before model development begins. These limits specify the maximum numbers of evaluated iterations, iterations without improvement and specialist-agent dispatches, as well as the maximum elapsed time. The agents then conduct successive research iterations autonomously under the Auto-mode prompting policy, minimizing the need for researcher intervention in routine modeling decisions.

### Research Policy in Auto Mode

During Auto-mode execution, the ORCHESTRATOR agent follows a staged research policy. The agents first audit the data, clarify the biological meaning of the assay readout, establish a validation protocol and develop an initial baseline model. They then identify candidate modeling strategies based on accumulated research evidence, a catalog of 35 documented modeling components and targeted literature searches within predefined limits, prioritizing methodologically distinct model families over minor variants. The EXECUTE agent implements each proposed experiment, and the EVALUATE agent independently assesses its outcomes. Research findings, unsuccessful experiments and limitations of the tested strategies are preserved in the research memory system. Each run concludes with a summary of findings, remaining uncertainties and recommended next steps.

Auto mode distinguishes technical modeling decisions delegated to agents from decisions requiring researcher judgment. Agents are responsible for feature selection, model family selection, training configurations and technical troubleshooting. Decisions concerning biological interpretation, measurement units, censoring, replicate handling, assay changes and scope expansion are reserved for researchers and communicated through structured decision requests. Model selection is based exclusively on development-set validation results. The agent prompts are provided in SI Section S8.

### Data Preparation for the OpenADMET PXR Challenge

Table 4 summarizes the assays used for target regression, auxiliary pretraining and assessment of nonspecific activity.

#### Target activity endpoint

The target training set comprised 4,140 compounds with pEC_50_ values measured in the challenge dose-response assay. The assay records molecular responses across concentrations and fits a dose-response curve to estimate EC_50_. For molecule *i*, the target label is *y_i_* = *−* log_10_(EC_50*,i*_/M), where M denotes the molar concentration unit, and higher pEC_50_ indicates a lower concentration required for a half-maximal effect. The agents also retained challenge counter-screen records, which measure responses in a control system lacking PXR expression, providing evidence for identifying potentially nonspecific signals.

#### Single-dose measurements

Challenge single-dose screening expanded the available activity data by covering some molecules without dose-response labels. Each screening record pairs a single assay concentration with the corresponding reporter response.

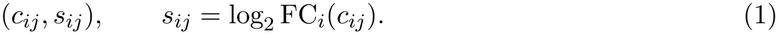

Here, *c_ij_* is the concentration in the *j*th record for molecule *i*, FC*_i_*(*c_ij_*) is the fold change in reporter signal at that concentration, and *s_ij_* is its base-two logarithm. A molecule can have separate records at several predefined concentrations. Screening readings therefore describe response magnitude at a given concentration, while EC_50_ describes the concentration required for a half-maximal effect. The agents estimated their empirical relationship using molecules with both types of measurement.

#### Auxiliary label construction

To derive one auxiliary label per molecule, the agents first averaged its screening readings across the available concentrations.

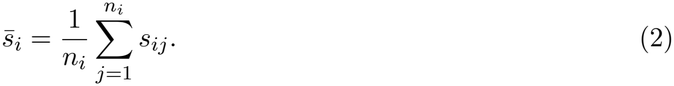

Here, *s̄*_*i*_ is the mean of the *n_i_* available log-fold-change readings for molecule *i*, and *s_ij_* is its *j*th reading. Using molecules with both screening readings and measured pEC_50_, the agents fitted a linear regression to map the mean response to the target scale.

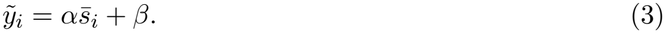

Here, *ỹ*_*i*_ is the estimated auxiliary label on the pEC_50_ scale for molecule *i*, *s̄*_*i*_ is its mean screening response, and *α* and *β* are the fitted slope and intercept. The saved pretraining table retained measured target labels for exact SMILES matches and used mapped estimates for the remaining screening molecules. Mapping details are provided in SI Section S1.

#### External activity data

The agents further expanded the auxiliary data with public PXR activity records from PubChem ^35^ and ChEMBL ^36^. These records included half-maximal activity concentrations (AC_50_), half-maximal inhibitory concentrations (IC_50_), and EC_50_ endpoints. Available concentration endpoints were converted to the negative base-ten logarithm of molar concentration. The expanded pretraining pool also included weak labels derived from categorical activity records. For low-activity calibration, we prepared a separate classifier training set from the Active and Inactive records in PubChem AID 1346982. Endpoint definitions and label processing are described in SI Section S1. We used pEC_50_ values measured in the challenge dose-response assay as HF labels for target regression. The single-dose screen provided indirect potency estimates, and the external PXR assays differed in experimental conditions and endpoints, with some reporting only categorical activity.

We therefore used the screening-derived estimates and external assay labels as LF supervision.

### Multi-fidelity Learning

We combined supervision from the target and auxiliary assays through multi-fidelity learning. Selected representation branches were pretrained on the expanded pool of auxiliary labels and retained target measurements. The agents transferred these pretrained models to the HF task in two ways. One group of branches continued to update model parameters, adapting molecular representations and predictions to the target assay through fine-tuning. The other group kept the representation models fixed, extracted molecular features, and trained regression models using HF labels. Pretraining and transfer configurations are in SI Section S3.1.

### PXR-Evo Architecture and Training

Using these data and supervision, we constructed the five-layer PXR-Evo predictor with QSAR-Evo. The predictor comprises a base model covering the full activity range and adjustments targeting specific regions (Fig. 4). L1 combines molecular representations, and L2 adds information while retaining this backbone. L3 and L4 use structural features and descriptors, respectively, to train specialized regressors for highly active molecules, termed expert models. L5 uses external classification signals to selectively correct low-activity predictions. Table 5 summarizes the inputs and prediction update at each layer.

**Table 5:**
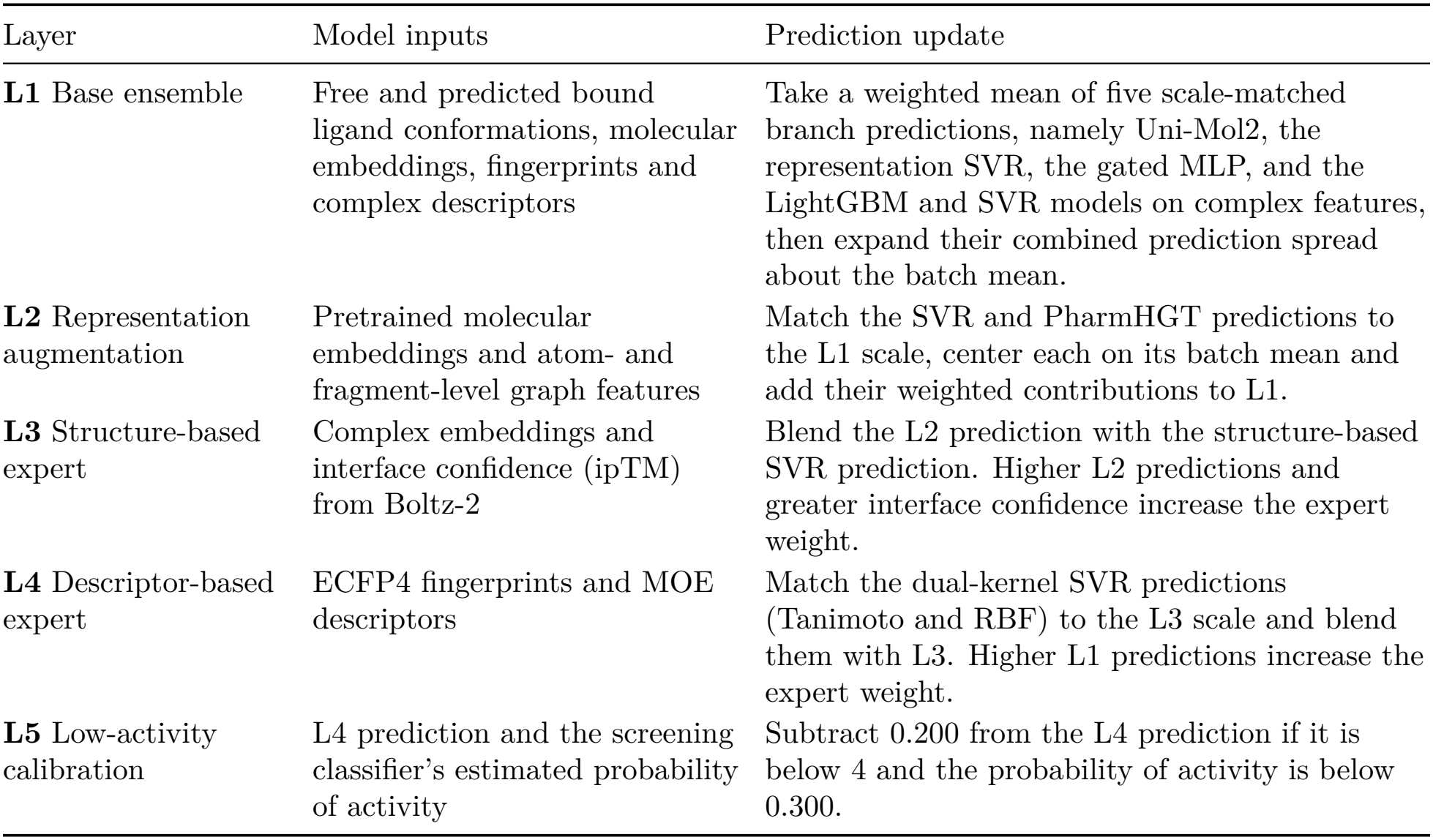
PXR-Evo architecture and layer-wise updates to predicted pEC_50_.

For the competition submission, we used model predictions and structural confidence scores across the fixed batch of 513 challenge compounds to align branch predictions and determine compound-specific fusion weights.

PXR-Evo development used scaffold-grouped five-fold cross-validation, in which compounds sharing a Bemis–Murcko scaffold fall in the same fold. ^47^ Candidates were compared by the RAE of their pooled OOF predictions. Selection also considered contributions to the existing ensemble, live leaderboard feedback on Set 1, and, in Phase II, the released Set 1 labels. Sample filtering and fold assignment are given in SI Sections S1 and S2.1.

After unblinding, we compared PXR-Evo with 17 baselines on all 513 test compounds for Phase I and on the 260 Set 2 compounds for Phase II, using the submitted PXR-Evo predictions for each phase. Tables 2 and 3 report the seven representative baselines, and Fig. S2 gives the complete Phase I comparison. These comparisons report the official regression and ranking metrics together with supplementary screening metrics, computed directly from the saved predictions. Phase I baselines were trained on the competition dose-response training set, and Phase II baselines were retrained with the released Set 1 labels added. Hyperparameters were selected by scaffold cross-validation within each training set (SI Section S2.2). Metric definitions and statistical analyses are given in SI Section S2.

#### L1: Base model fusion

Free-ligand conformations describe the molecule’s intrinsic geometry, while predicted bound conformations reflect spatial structures that it may adopt in the receptor environment. Two Uni-Mol2 branches learned three-dimensional molecular representations from these two sets of ligand coordinates separately.^31^ Bound conformations were taken from PXR–ligand complexes predicted with Boltz-2. ^48^ Together with the molecular connectivity and interaction feature branches, they form the L1 base predictor. Both geometric branches were initialized from the same checkpoint learned from this pretraining pool, then fine-tuned using HF labels. The branch predictions, *p*_free_ and *p*_bound_, are combined equally as *p*_geo_ = (*p*_free_ + *p*_bound_)/2.

To add molecular connectivity and substructure information, the agents supplied pretrained MiniMol and MoLFormer vectors together with fingerprints to SVR, yielding *p*_svr_.^30,49^ These inputs included vectors from a D-MPNN, which learned graph features along chemical bonds during LF pretraining and remained fixed for HF regression. ^7^ A separate multilayer perceptron (MLP) branch encoded the same feature groups through independent encoders. Its gating network assigned molecule-dependent weights to each input group, yielding *p*_mlp_. These two branches add molecular-connectivity information to the geometric predictions through fixed feature combinations and learned feature weighting, respectively.

The agents trained the auxiliary SVR on 168 ProLIF interaction features extracted from predicted PXR–ligand complexes to obtain *p*_asv_.^50^ The auxiliary LightGBM model combined these features with ESP-DNN charge statistics and charge–pocket geometry features to obtain *p*_lgb_.^51,52^ Because these features depend on predicted structures, complex confidence adjusted their fusion weights. Each regression branch’s test predictions were averaged across training folds and, when multiple random seeds were used, across seeds. Branch configurations are in Tables S2 and S3.

Before combining the five branches, we matched the mean and spread of each branch’s predictions to those of a reference ensemble saved during development. The weights of the two auxiliary structural predictors increased with the standardized confidence of the predicted complex. We then expanded the spread of the weighted predictions about their batch mean to offset the narrowing introduced by averaging.

#### L2: supplementary representations

L2 adds new representations to the base prediction as small increments. The agents combined fixed CLAMP, da4mt-mtr-60, and ChemFM-3B molecular vectors for SVR. ^53–55^ A second branch, PharmHGT, jointly learned atom and molecular fragment representations. ^56^ We matched each supplementary branch to the L1 prediction scale and subtracted its batch mean before adding its weighted contribution to L1. This allowed the two branches to adjust individual predictions while preserving the mean L1 prediction across the batch. Branch training details are in SI Sections S3.2 and S3.3.

#### L3: structure-based expert

L3 uses internal complex representations from single-sequence Boltz-2 predictions to train an SVR structure-based expert on the highest-activity 30% of eligible training compounds, selected by measured pEC_50_. Its fixed-length input vectors aggregate features of protein residues, ligand atoms, and their relationships. Feature construction and training sample selection are in SI Section S3.4. L3 and L4 each blend the preceding layer’s prediction with an expert prediction for compound *i* through

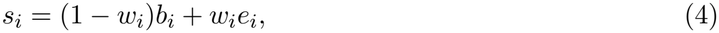

where *s_i_* is the layer output, *b_i_* is the preceding layer’s prediction, *e_i_* is the expert prediction on the scale used for fusion, and *w_i_* is the expert weight. In L3, the structure-based expert weight increases with the compound’s L2 prediction relative to the batch and with the standardized confidence of its predicted protein–ligand interface. We measured interface confidence using the interface predicted template modeling score (ipTM) from public Boltz-2 predictions for PXR.^57^

#### L4: descriptor-based expert

L4 uses ECFP4 fingerprints for molecular substructures and MOE descriptors for molecular properties. ^58,59^ The agents applied the same activity-based selection rule to the eligible compounds for this second SVR expert. They calculated fingerprint and continuous descriptor similarities separately and combined them equally for regression. Kernel functions and preprocessing are in SI Section S3.4. For L4, we matched the descriptor-based expert’s predictions to the L3 scale before blending them with L3. The expert received greater weight for compounds with higher L1 predictions relative to the batch.

#### L5: low-activity calibration

L5 selectively calibrates low-activity predictions using external activity classifications. Using PubChem AID1346982 quantitative high-throughput screening (qHTS) data, the agents trained a three-class gradient boosting model on ECFP4 fingerprints. Active records with valid potency readings were divided by activity level into two classes. The classifier and L4 regressor jointly determine which predictions receive a downward adjustment.

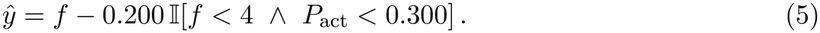

Here, *f* is the L4 prediction and *P*_act_ is the sum of the classifier probabilities for the two active classes. The indicator I equals one when both values fall below their thresholds and zero otherwise, giving the final pEC_50_ prediction *ŷ*. Class construction and parameter selection are in SI Section S4.2.

## Data Availability

The OpenADMET PXR challenge data are available on Hugging Face.^25^ Auxiliary PXR data are available from PubChem ^35^ (AIDs 1346982 and 1346985) and ChEMBL^36^.

## Code Availability

The QSAR-Evo project page (https://aidd.rc.ufl.edu/app/qsar-evo/) links to the source code repository at https://github.com/AIDD-LiLab/QSAR-Evo. The PXR-Evo web predictor is available at https://aidd.rc.ufl.edu/app/pxr/.

## Notes

https://doi.org/10.57967/hf/9731

### Competing Interest Statement

The authors have declared no competing interest.

